# TDP-43 and ELAVL3 Loss-of-function forms a Feed-forward Cascade Amplifying Neurodegeneration

**DOI:** 10.64898/2026.12.18.775255

**Authors:** Xinyuan Chen, Charles Mordaunt, Luis Garcia-Price, Bonna Sheehan, Bruno Araujo, Thomas Westergard, Amar Kar, Hong Zhang, Andrew McCarthy, Prerak Desai, Quinn Lu, Sanjay Kumar, Jamie Ifkovits

**Affiliations:** Respiratory, Immunology and Inflammation Biology Unit, GSK, 1250 S. Collegeville Rd, Collegeville, PA 19426, USA; Human Genetics and Genomics, GSK, 1250 S. Collegeville Rd, Collegeville, PA 19426, USA; Genetic Medicine Discovery, GSK, 1250 S. Collegeville Rd, Collegeville, PA 19426, USA

## Abstract

TDP-43 nuclear depletion and cytoplasmic aggregation are pathological hallmarks of neurodegenerative diseases including amyotrophic lateral sclerosis and frontotemporal dementia. TDP-43 loss-of-function triggers mis-splicing and inclusion of cryptic exons in multiple transcripts, which leads to loss of functional protein and/or formation of truncated cryptic peptides. ELAVL3, a neuron-specific RNA binding protein, contains a TDP-43 regulated cryptic exon, the inclusion of which leads to ELAVL3 protein loss via nonsense-mediated decay. ELAVL3 nuclear loss and downregulation were also reported as an early signature in ALS/FTD patient tissues and in vitro models, potentially upstream of TDP-43 pathology. However, the mechanistic interplay between these two RNA binding proteins and resulting impact on neurodegeneration remains unclear. Here, we confirmed that ELAVL3 is downregulated in neuronal models following TDP-43 loss through cryptic splicing coupled to nonsense-mediated decay. Loss of ELAVL3 results in neurite degeneration, specifically reduced neurite length and branch points, when perturbed in electrically synchronized mature iPSC-derived neurons. While loss of ELAVL3 did not shift TDP-43 localization, it downregulated TDP-43 expression and promoted cryptic splicing of known TDP-43 regulated genes including STMN2. Analyses of TDP-43 and neuronal ELAVL CLIP-seq datasets identified a large overlap between neuronal ELAVL RNA targets and genes containing cryptic exons that are repressed by TDP-43. Moreover, rescue and restoration of ELAVL3 expression via a splice-switch oligo also rescued STMN2 cryptic splicing in iPSC-neurons and SH-SY5Y cells with TDP-43 knockdown. Together, these data suggest that ELAVL3 may function as a co-regulator of the TDP-43-regulated cryptic splicing landscape in ALS/FTD, and loss-of-function of TDP-43 and ELAVL3 forms a feed-forward cascade that amplifies neurodegeneration.

## Introduction

TDP-43 proteinopathy is a hallmark pathology in nearly 90% of amyotrophic lateral sclerosis (ALS), and in ~50% of frontotemporal dementia (FTD) and reportedly up to 50% of Alzheimer’s disease (AD) (Neumann et al., 2006, Arai et al., 2006, Amador-Ortiz et al., 2007, Josephs et al., 2014). One function of TDP-43 is to operate as an RNA binding protein (RBP) that regulates RNA metabolism including splicing, transport, stability, and translation (Ling et al., 2013). TDP-43 nuclear loss results in over one hundred mis-regulated cryptic splicing events that subsequently results in loss of functional proteins through nonsense mediated decay (NMD) and/or formation of truncated cryptic peptides leading to widespread consequences in neurodegenerative diseases (Ling et al., 2015). Well-characterized cryptic exon-containing genes include STMN2, an axon maintenance factor, the loss of which impairs neural health, and UNC13A, a regulator of synaptic neurotransmitter release, the loss of which affects ALS disease progression (Klim et al., 2019, Melamed et al., 2019, Ma et al., 2022, Brown et al., 2022). Splice-switch oligos targeting restoration of STMN2 or UNC13A are currently in clinical trials for the treatment of sporadic ALS (QurAlis, 2022, Trace Neuroscience, 2026). Understanding the role and biology of remaining TDP-43 regulated cryptic splicing and their potential therapeutic opportunities on neurodegenerative diseases is an area of active exploration.

ELAVL3 belongs to the ELAVL gene family, which includes three other paralogs (ELAVL1, ELAVL2, and ELAVL4). ELAVL1 is ubiquitously expressed, while ELAVL2, 3, and 4 are neuron-specific, collectively known as neuronal ELAVL. ELAVLs are RBPs that shuttle between the nucleus and the cytoplasm, known to regulate mRNA stability, alternative splicing, and alternative polyadenylation of mRNA transcripts (Hilgers, 2023). The four paralogs share highly conserved RNA recognition motifs with 90% amino acid similarity, while the N-terminus and hinge region show low sequence conservation (Mulligan and Bicknell, 2023). ELAVL3 is essential for axonal maintenance by modulating its RNA targets and its loss causes progressive axonal degeneration in nElavl-null Purkinje neurons and motor impairment including gait abnormalities and tremor in knockout mice (Ogawa et al., 2018). Elavl3 also regulates glutamate levels and neuronal excitability, and Elavl3 knockout mice additionally exhibit seizures (Ince-Dunn et al., 2012). In primary human neurons, repressing miR-124 and ELAVL3 led to the downregulation of genes involved in neuronal function and process outgrowth, as well as cellular phenotypes of reduced inward currents and neurite outgrowth (Lu et al., 2021).

Transcriptomic studies of spinal motor neurons from postmortem sporadic ALS patients identified consistent ELAVL3 transcript downregulation (Diaz-Garcia et al., 2021). Depletion of normal nuclear ELAVL3 localization and a shift towards cytoplasmic accumulation were identified as neuropathological phenotypes in ALS patient tissues. The authors observed a greater number of cells with ELAVL3 mislocalization compared to that of TDP-43 in the same tissues, leading them to hypothesize that ELAVL3 dysregulation may be upstream of TDP-43 nuclear loss. Consistent with this hypothesis, in long-term culture of ALS patient iPSC-derived motor neuron models, ELAVL3 was downregulated prior to downregulation of STMN2, whose cryptic splicing is known to be highly sensitive to TDP-43 loss (Rothstein et al., 2025, Agra Almeida Quadros et al., 2024). Similarly, single-cell RNA-seq study of iPSC motor neurons also reported ELAVL3 decline as one of the early marker genes that persists into end-stage, as cross-validated by immunostaining of ELAVL3 in postmortem spinal cords from ALS patients (Ho et al., 2021). However, other groups have demonstrated that ELAVL3 cryptic splicing is regulated by TDP-43 loss-of-function. Analysis of ALS spinal cords identified a cryptic ELAVL3 exon 4a that causes ELAVL3 downregulation (Costantino et al., 2024). NMD inhibition in iPSC models further showed that ELAVL3 cryptic exon inclusion results in NMD and subsequent protein loss (Zeng et al., 2025, Sinha et al., 2025).

To understand the mechanistic interplay between TDP-43 and ELAVL3, we investigated their functional roles in iPSC-derived NGN2-induced neuronal model. Using knockdown of TDP-43 and ELAVL3, with STMN2 cryptic splicing as a readout, we confirmed and further defined the crosstalk between ELAVL3 and TDP-43 and showed that their loss of function forms a feed-forward cascade that amplifies neurodegeneration.

## Results

### ELAVL3 is downregulated in cellular models with TDP-43 knockdown via cryptic splicing coupled to nonsense-mediated decay

ELAVL3 nuclear depletion and downregulation in ALS has been reported by Diaz-Garcia and colleagues (Diaz-Garcia et al., 2021). We mined the database of TDP-43-dependent and -independent cryptic splicing and found a trend of ELAVL3 downregulation in large cohorts of ALS/FTD patients’ RNA-seq data generated by NYGC ALS consortium and in vitro models with TDP-43 perturbation (**Supplementary Figure 1**) (Liu et al., 2019, Menden et al., 2023, Brown et al., 2022, Klim et al., 2019, Newton et al., 2026). To confirm the TDP-43 regulation of ELAVL3, we performed knockdown of TDP-43 expression in iPSC-derived NGN2 neurons using a doxycycline inducible shRNA lentivirus system (**Supplementary Figure 2A**). Selected cells were treated with a small molecule inhibitor of SMG1, 11j, to block NMD for 24 hours before harvesting. At 14 days after knockdown, cells were lysed for RNA and protein analysis using semi-quantitative PCR and Western blot, respectively. We found inhibition of NMD largely boosted the accumulation and detection of ELAVL3 cryptic exon transcripts, thus confirming ELAVL3 transcripts containing a cryptic exon are targeted via NMD (**Supplementary Figure 2B**). Immunoblot analysis suggested a decrease in ELAVL3 protein level upon TDP-43 knockdown, consistent with the RNA level splicing changes of increased cryptic exon containing transcript but decreased full-length transcripts (**Supplementary Figure 2C**) as shown by another group (Zeng et al., 2025).

### Loss of ELAVL3 results in neurite degeneration in mature iPSC neurons

To investigate if ELAVL3 loss-of-function results in any disease-relevant phenotypes, we used a co-culture system of iPSC-derived NGN2 neurons (henceforth noted as NGN2 neurons) and mouse astrocytes to investigate ELAVL3 function. DIV 7 NGN2 neurons and mouse astrocytes were plated, and Synapsin promoter-driven orange fluorescence reporter lentivirus was transduced on DIV 11 to monitor the neurite outgrowth and degeneration **(Figure 1A)**. Subsequently, ELAVL3 shRNA lentivirus was transduced on DIV 24, when the NGN2 neurons had reached functional electrical network maturation, modeling a therapeutic rather than a preventive setting. Live cell imaging using Incucyte was carried out from DIV 19 through DIV 34 to monitor the dynamic changes of neurons. Compared with non-targeting control (NTC), ELAVL3 knockdown resulted in reduced neurite outgrowth in mature NGN2 neurons **(Figure 1B)**. Analyses and quantifications of neurite length and number of branch points using the Incucyte NeuroTrack module showed an increase up to DIV 24 (time point for functional maturation) and then declined starting five days after ELAVL3 shRNA lentivirus transduction and resulting ELAVL3 knockdown **(Figure 1C-D)**. Area under curve quantification indicated a significant loss of neurite length and number of branch points after ELAVL3 knockdown at two different MOIs **(Figure 1E-F)**. Additionally, RT-qPCR analysis confirmed the knockdown of ELAVL3 **(Figure 2D)**. ELAVL1, ELAVL2, and ELAVL4 expression remained unchanged at the end of ELAVL3 knockdown, suggesting lack of cross-activation of these ELAVL RNA-binding protein paralogs, and that the loss of ELAVL3 cannot be readily rescued by its paralogs (**Supplementary Figure 3A**). In contrast, ELAVL3 overexpression downregulated ELAVL2 and ELAVL4, suggesting that cross-regulation among neuronal ELAVLs occurs upon ELAVL3 overexpression but not upon knockdown (**Supplementary Figure 3B**). The data suggest that ELAVL3 loss in mature NGN2 neurons impairs neurite outgrowth, specifically neurite length and branch points, and that its paralogs cannot compensate for this loss.

**Figure 1.**
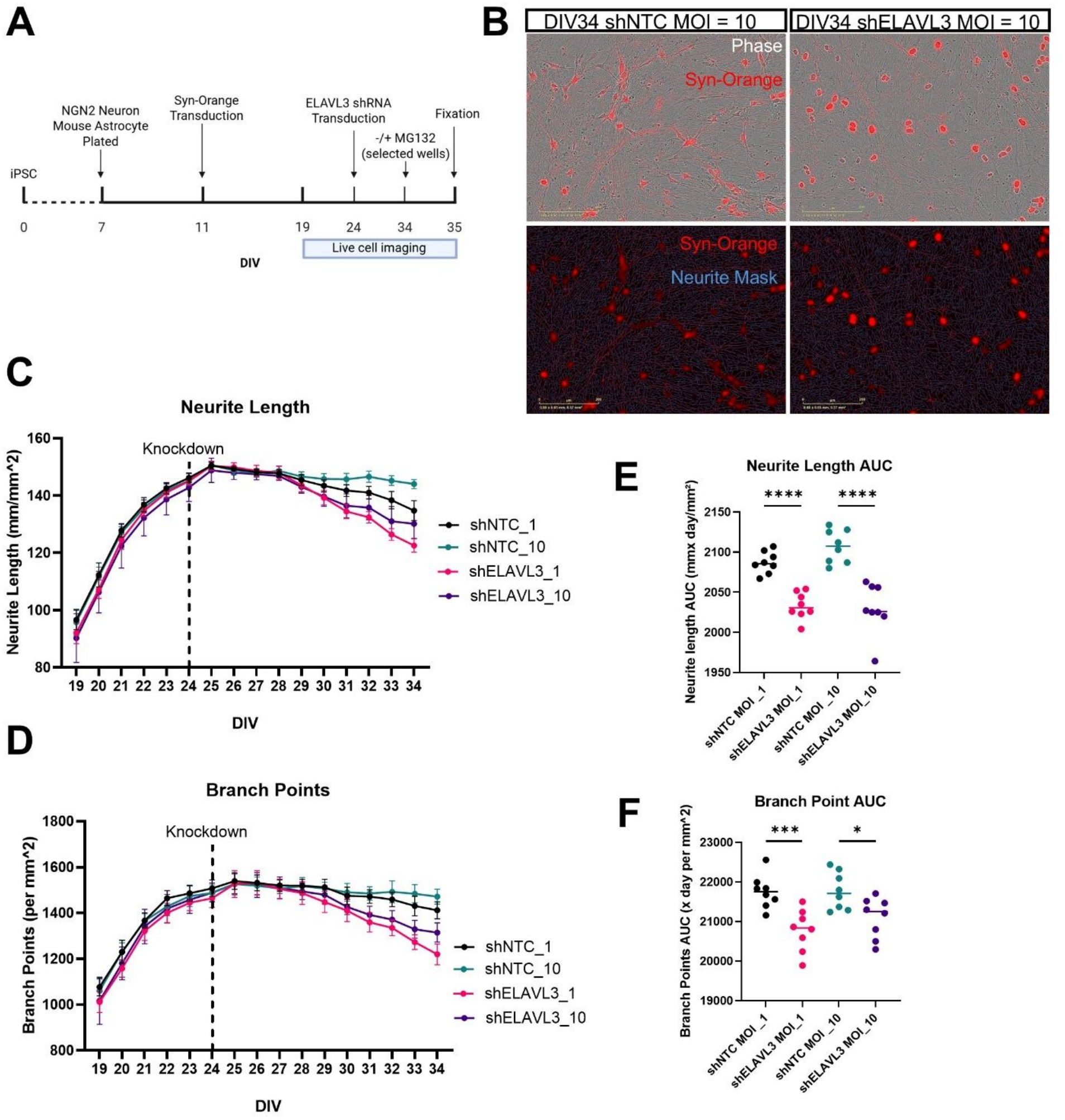
Loss of ELAVL3 results in neurite degeneration in mature iPSC NGN2 neurons. **(A)** Schematics for shRNA mediated ELAVL3 knockdown in iPSC derived NGN2 neuron and primary mouse astrocyte co-culture. **(B)** Representative phase and fluorescence images of DIV34 co-culture transduced with Non-targeting control or ELAVL3 shRNA. NTC, Non-targeting control. MOI, multiplicity of infection. **(C-D)** Time-course neurite length and branch point quantifications from DIV19-DIV34 at NTC or ELAVL3 knockdown condition at MOI = 1 or 10. **(E-F)** Statistical significance of neurite length and branch point AUC was assessed by one-way ANOVA followed by Dunnett’s multiple comparisons NTC vs. ELAVL3 knockdown. Data are mean ± SD (n = 8). *, p <0.05; ***, p < 0.001; ****, p < 0.0001.

**Figure 2.**
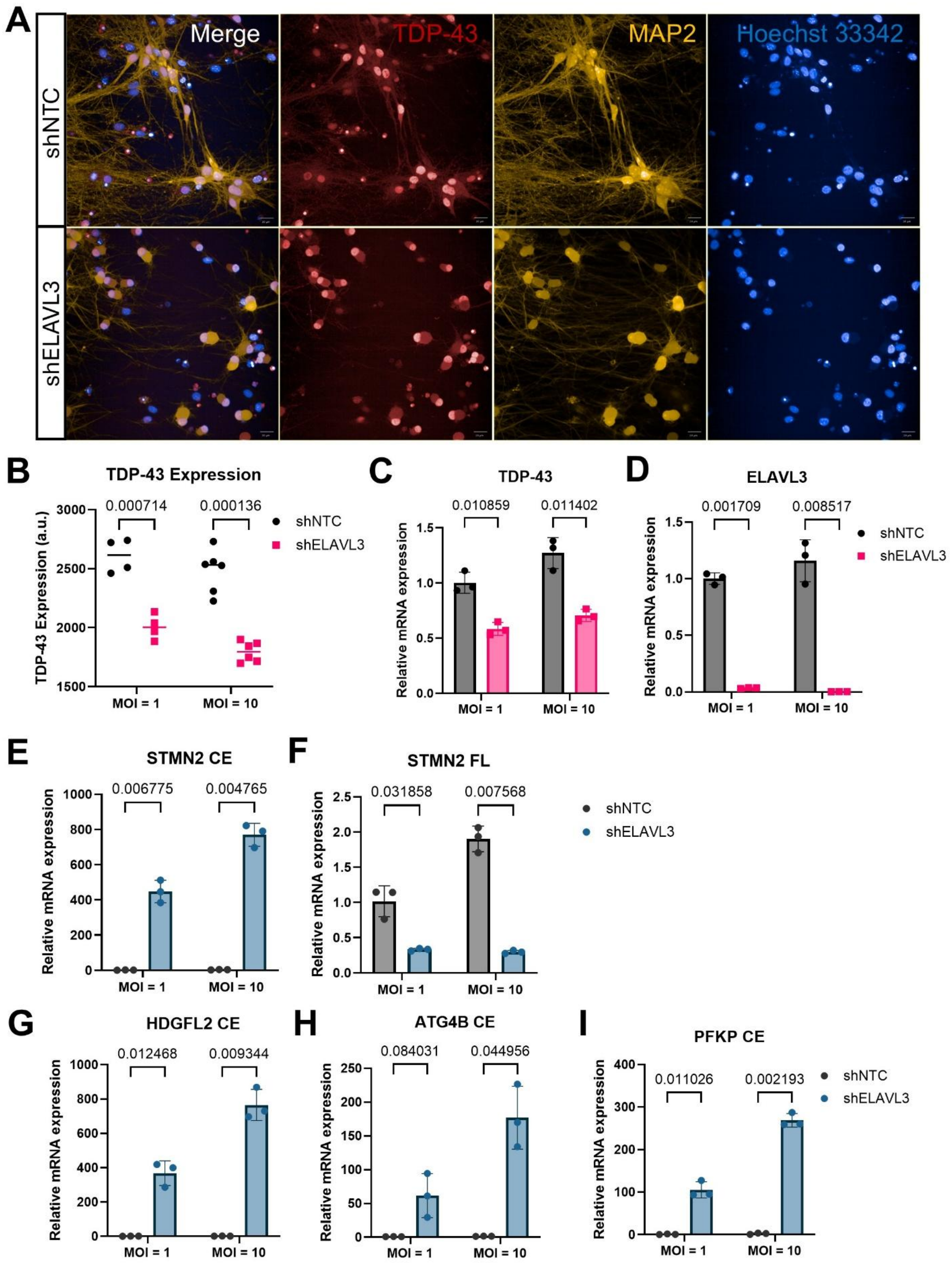
Loss of ELAVL3 does not shift TDP-43 localization but downregulates its expression. **(A)** Representative immunocytochemistry staining images of NGN2 neurons and mouse astrocytes co-culture with ELAVL3 shRNA knockdown or NTC. **(B)** Quantification of TDP-43 protein expression in immunocytochemistry in response to ELAVL3 knockdown or NTC at MOI = 1 and 10. **(C-D)** RT-qPCR analysis of relative mRNA expression of TDP-43 and ELAVL3 in response to ELAVL3 knockdown or NTC at MOI = 1 and 10. **(E-F)** RT-qPCR analysis of relative mRNA expression STMN2 cryptic exon and full-length transcripts in ELAVL3 knockdown. **(G-I)** RT-qPCR analysis of additional cryptic exon transcripts, HDGFL2, ATG4B, and PFKP, in ELAVL3 knockdown. CE, cryptic exon transcripts; FL, full-length transcripts. Statistical significance was analysed by unpaired t-test with Welch correction, and multiple comparison correction using Holm-Šídák method. Adjusted p-value displayed. Data are mean ± SD (n = 3-6).

### Loss of ELAVL3 leads to TDP-43 expression downregulation

Given both ELAVL3 and TDP-43 are RBPs that share similar functions in splicing, RNA stability, and translation, we investigated if ELAVL3 and TDP-43 cross-regulate each other and/or share functional redundancy. We explored if modulation of ELAVL3 would impact TDP-43 expression or nuclear localization by staining for TDP-43 protein in NGN2 neurons following ELAVL3 knockdown. In parallel, NGN2 neurons were treated with the 26S proteosome inhibitor, MG132, as a positive control to induce TDP-43 nuclear to cytoplasmic mis-localization and image acquisition was performed using Opera Phenix high content imaging system (**Figure 2A, Supplementary Figure 4A**). As expected, MG132 treatment at 1 µM for 24 hours resulted in a significant reduction in nuclear to cytoplasmic ratio of TDP-43 (**Supplementary Figure 4B**). However, there were no significant changes in the nuclear-to-cytoplasmic ratio of TDP-43 in ELAVL3 knockdown cells, indicating that its subcellular localization was unaffected (**Supplementary Figure 4C**). In contrast, ELAVL3 knockdown significantly decreased total (nuclear and cytoplasmic) TDP-43 expression (**Figure 2B**). RT-qPCR analysis of ELAVL3 and TDP-43 expression further confirmed the efficacy of knockdown and the loss of TDP-43 on RNA level (**Figure 2C-D**). Interestingly, RT-qPCR analyses of established TDP-43 cryptic splicing targets, including STMN2, HDGFL2, ATG4B and PFKP (Klim et al., 2019, Melamed et al., 2019, Irwin et al., 2024, Torres et al., 2024, Ling et al., 2015), showed a significant increase in the expression of their corresponding cryptic exon-containing transcript in response to ELAVL3 knockdown at multiple MOIs (**Figure 2E, G-I**). The counterpart full-length STMN2 transcripts had reduced expression in response to ELAVL3 knockdown (**Figure 2F**). Together, these data suggest that loss of ELAVL3 potentially directly contributes to the mis-regulation of TDP-43 cryptic splicing targets, or indirectly through its downregulation of TDP-43 expression in neurons.

### Neuronal ELAVLs may function as co-regulators of TDP-43 regulated cryptic splicing landscape in ALS/FTD

To address if ELAVL3 and TDP-43 share a broad range of cryptic splicing targets, we assessed the overlap between RNA substrates regulated by TDP-43 and ELAVL3, as well as the cryptic splicing landscape regulated by these two proteins. A four-way overlap analysis was performed using TDP-43 CLIP-seq targets and neuronal ELAVL CLIP-seq targets available in the ENCORI database (Zhou et al., 2026), cryptic splicing genes identified in two independent studies (Newton et al., 2026, Ma et al., 2022) with the results summarized in the UpSet plot (**Figure 3A**). As expected, the vast majority of cryptic exon containing genes are TDP-43 targets. 123 out of 136 (90.4%) cryptic splicing genes identified by Newton and colleagues, and 62 out of 66 (93.9%) cryptic splicing genes identified in Ma and colleagues, overlap with TDP-43 CLIP-seq targets reported in the ENCORI database. This is in line with the well-established role of TDP-43 pathology in cryptic exon mis-regulation (Ling et al., 2015). Notably, 60 out of 66 (90.9%) genes in Ma’s findings and 84 out of 136 (61.8%) genes in Newton’s findings were neuronal ELAVL RNA targets. Coupled with the aforementioned cryptic splicing events that occur downstream of ELAVL3 knockdown (Figure 2E-I), this analysis suggests neuronal ELAVL proteins potentially regulate a broader number of cryptic splicing transcripts, with a large overlap of the cryptic splicing landscape already identified with and attributed to TDP-43 pathology.

**Figure 3.**
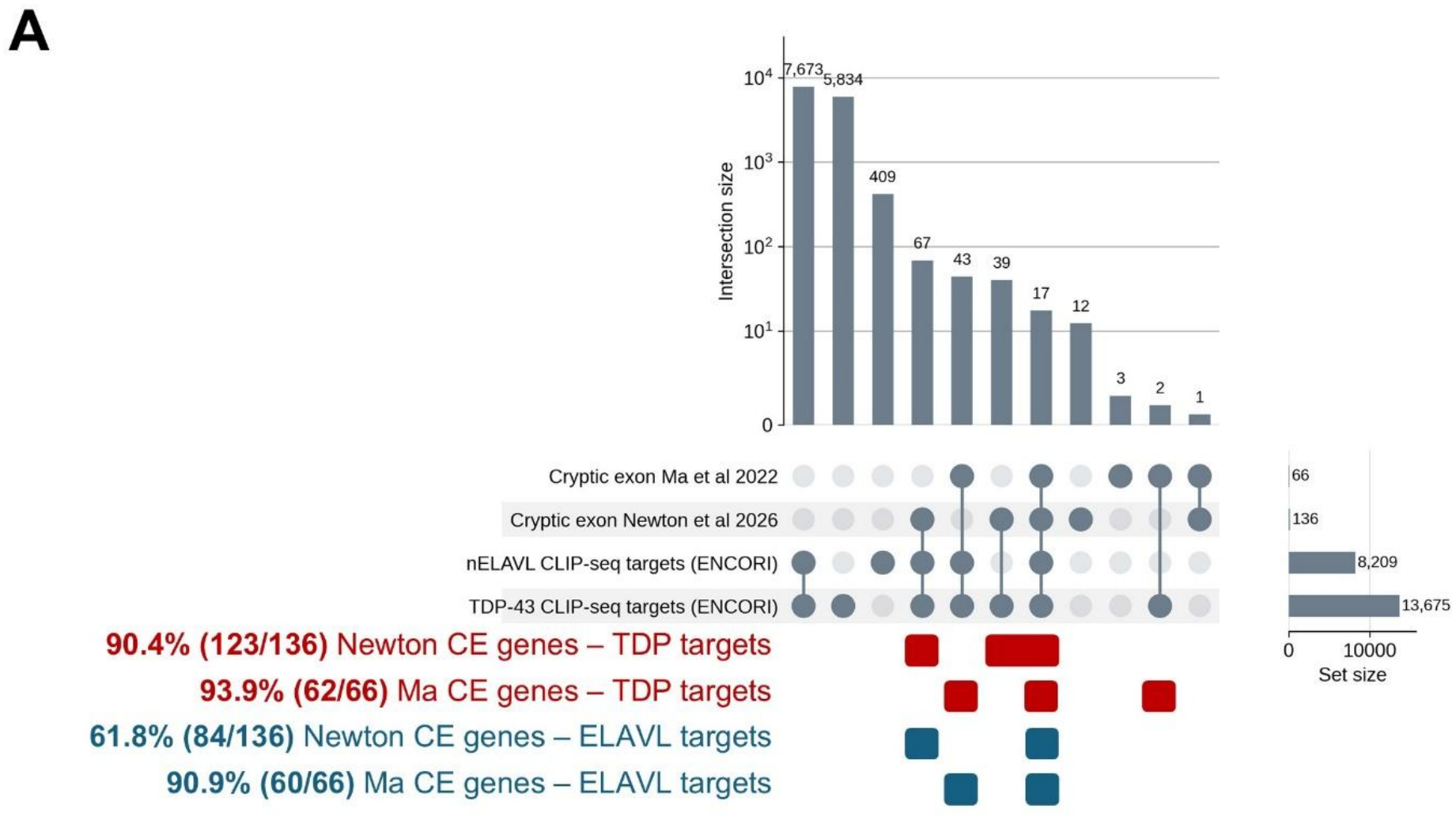
Neuronal ELAVLs may function as co-regulators of TDP-43 regulated cryptic splicing landscape. **(A)** UpSet plot showing the intersections across four data lists, TDP-43 CLIP targets, Neuronal ELAVL CLIP targets, and cryptic exon containing genes identified by Ma and Newton.

### ELAVL3 splice-switch oligo rescues the TDP-43-dependent ELAVL3 and STMN2 cryptic splicing in NGN2 neurons

To explore the therapeutic potential of ELAVL3, we utilized tool splice-switch oligos (SSO) targeting ELAVL3 to assess its potential rescue effects in cellular model of TDP-43 loss-of-function. We first validated the efficacy of published ELAVL3 tool molecules in SH-SY5Y neuroblastoma cells (McEachin, 2025). An siRNA pool targeting TDP-43 was reverse-transfected into SH-SY5Y cells, and after 48 hours, the TDP-43 knockdown cells were transfected with one of five ELAVL3 tool SSOs (targeting a putative exonic splicing enhancer [ESE] or splice sites), a non-targeting control, or the reference positive control STMN2 SSO (McEachin, 2025, Baughn et al., 2023) (**Supplementary Figure 5A-B**). These steric-block ASOs have uniform 2’ MOE modifications with full phosphorothioate (PS) backbone chemistry. At 48 hours after ASO transfection, cells were lysed for RNA and protein analysis. RT-qPCR analysis of ELAVL3 confirmed the suppression of cryptic transcripts and the rescue of full-length transcripts, with stronger rescue effects seen with ASOs targeting the ESE and no noticeable difference with ASOs targeting splice sites (**Supplementary Figure 5C**). This result is in line with the data reported in the associated patent (McEachin, 2025). Western blot confirmed the rescue of ELAVL3 protein, consistent with the RNA-level full-length transcript data (**Supplementary Figure 5E**). Interestingly, ELAVL3 tool SSOs targeting ESE also repressed STMN2 cryptic splicing, to a level comparable to the positive control STMN2 SSO within 48 hours of treatment (**Supplementary Figure 5D**).

We then queried the molecular changes induced by treatment with the ELAVL3 tool SSOs in NGN2 neurons. shRNA targeting TDP-43 was transduced into DIV 11 NGN2 neurons to model the TDP-43 pathology (**Figure 4A-B**). At 10 days following transduction, prioritized ELAVL3 tool SSOs targeting ESE, together with the non-targeting control and the reference STMN2 positive control SSOs were dosed through gymnotic delivery, at two doses, 3 µM and 10 µM. RT-qPCR analysis confirmed the repression of ELAVL3 cryptic transcripts in a dose-dependent manner. Importantly, nearly 100% rescue of full-length transcripts was observed despite the variability in signal observed across replicates (**Figure 4C**). One ELAVL3 ASO (ELAVL3-ASO-2-ESE1) significantly reduced the cryptic splicing of STMN2 to nearly 50% compared with NTC, although no change in expression of the full length STMN2 transcript was observed in this study, likely reflecting partial rescue of TDP-43-dependent mis-splicing (**Figure 4D**).

**Figure 4.**
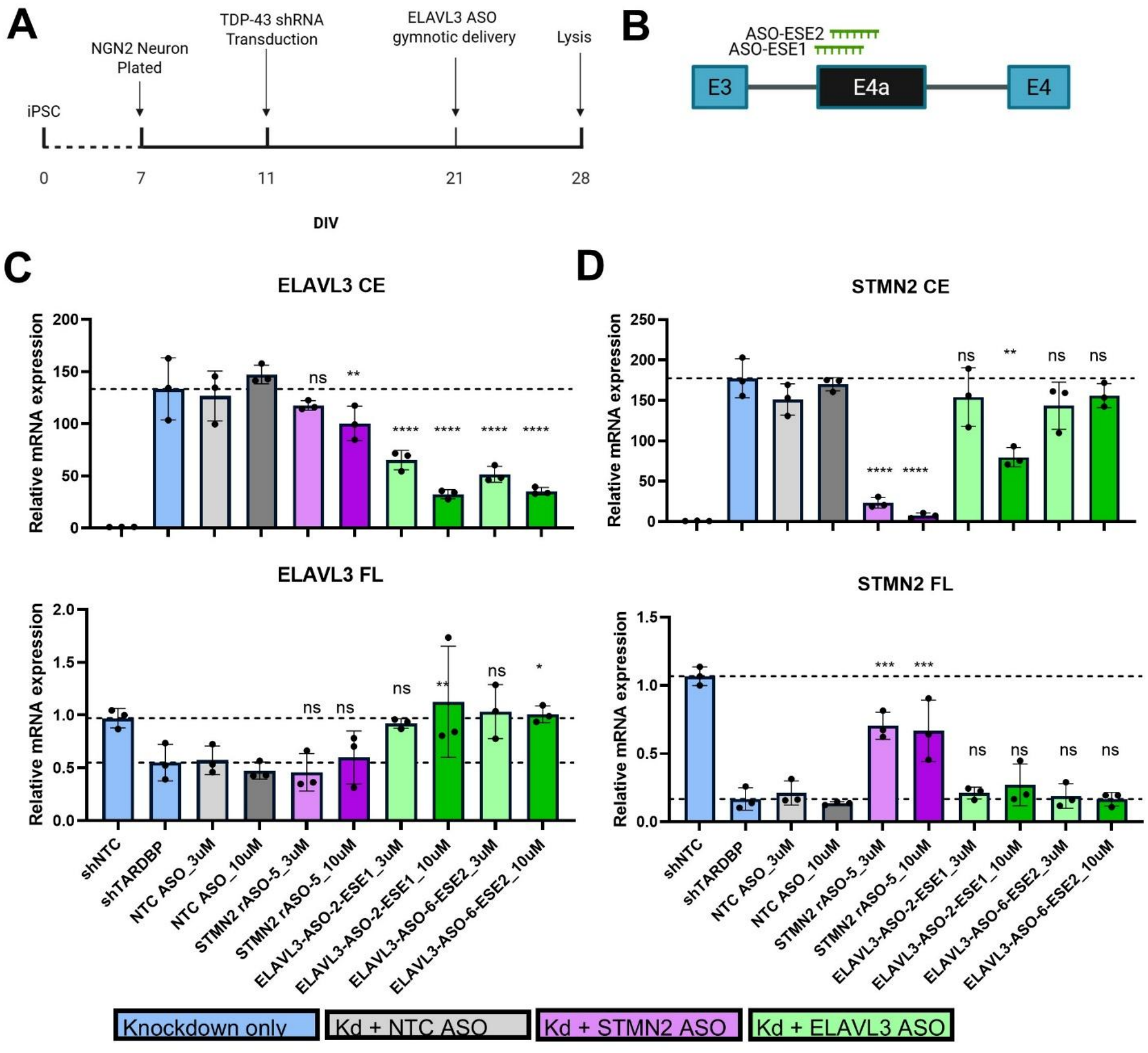
ELAVL3 splice-switch ASO rescues the TDP-43-dependent ELAVL3 and STMN2 cryptic splicing. **(A)** Schematics for shRNA mediated TDP-43 knockdown on DIV11 followed by ELAVL3 ASO gymnotic delivery on DIV21 in iPSC-derived NGN2 neurons. **(B)** Schematics of tool ELAVL3 ASO targeting putative exonic splicing enhancer site within cryptic exon 4a. **(C)** RT-qPCR analysis of ELAVL3 cryptic exon and full-length transcripts in response to Non-targeting control shRNA, TDP-43 knockdown shRNA (shTARDBP), TDP-43 knockdown rescued by Non-targeting control ASO, STMN2 ASO (STMN2 rASO-5), and two ELAVL3 ASOs (ELAVL3 ASO-2-ESE1 and ELAVL3-ASO-6-ESE2) at 3 µM and 10 µM doses. **(D)** RT-qPCR analysis of STMN2 cryptic exon and full-length transcripts in the conditions described above. CE, cryptic exon transcripts; FL, full-length transcripts. Data are mean ± SD (n = 3). Statistics were performed on log10-transformed values using two-way ANOVA with Dunnett’s test vs NTC ASO at matched doses (ASOs). *, p < 0.05; **, p < 0.01; ***, p < 0.001; ****, p < 0.0001; ns, not significant.

### Loss-of-function of TDP-43 and ELAVL3 forms a feed-forward cascade amplifying neurodegeneration

Our work revealed a model of TDP-43 and ELAVL3 as interconnected contributors that could amplify neurodegeneration **(Figure 5)**. In healthy neurons, TDP-43 is enriched in the nucleus, where it represses cryptic exon inclusion and thereby maintains normal expression of proteins including ELAVL3, STMN2, and other cryptic splicing targets, ensuring normal neuronal function. In contrast, in degenerating neurons, nuclear loss of TDP-43 results in dysregulated splicing and cryptic exon inclusion, which triggers NMD and subsequent protein loss of many TDP-43 targets, including ELAVL3. Loss of ELAVL3 further leads to the downregulation of TDP-43, which in turn directly or indirectly worsens the cryptic splicing of STMN2 and other TDP-43-regulated exons in the cryptic splicing landscape.

**Figure 5.**
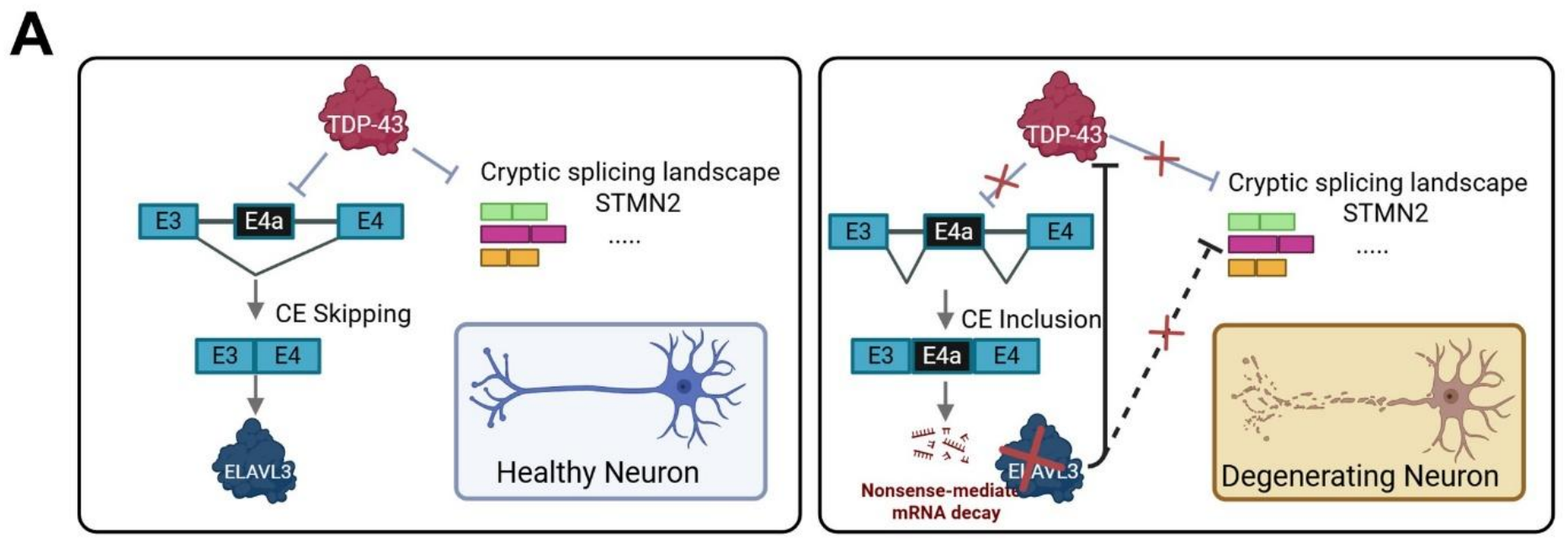
Proposed model of how TDP-43 and ELAVL3 loss-of-function form a feed-forward cascade amplifying neurodegeneration. **(A)** Proposed model of ELAVL3 and TDP-43 cross-regulatory network and its functional impact on cryptic splicing landscape in healthy versus degenerating neurons.

## Discussion

We found that ELAVL3 knockdown does not alter TDP-43 subcellular localization but reduces total TDP-43 expression in an iPSC-derived NGN2 neuronal model. Analysis of TDP-43 and ELAVL3 CLIP-seq RNA targets and cryptic exon genes suggests that these two RBPs may co-regulate over sixty percent of all genes shown to be involved in the cryptic splicing landscape identified in ALS/FTD. Our work provides insights into a cross-regulatory mechanism between two RBPs that share similar functions in regulating RNA metabolism and their collective contribution to maintaining neuronal function.

ELAVL3 emerges as a potential therapeutic target for ALS/FTD and restoration of ELAVL3 expression through SSO may slow neurite degeneration resulting from TDP-43 loss-of-function in neurodegenerative diseases. The loss of ELAVL3 results in phenotypes relevant to disease, such as neurite degeneration in vitro and gait abnormalities in vivo (Ogawa et al., 2018, Lu et al., 2021). The emergence of ELAVL3 loss as an early signature preceding TDP-43 pathology in ALS patient tissue and patient-derived iPSC models makes it an even more attractive candidate (Diaz-Garcia et al., 2021, Rothstein et al., 2025, Ho et al., 2021). Correcting ELAVL3 downregulation early in the disease could slow disease progression.

Correcting STMN2 splicing using an ELAVL3 SSO is a proof of concept for the mechanistic importance of ELAVL3 in rescuing TDP-43 pathology, as previously shown (McEachin, 2025) and reproduced by our study. Notably, the ELAVL3 SSO reduced the STMN2 cryptic exon transcript by approximately 50% without a significant change in full-length STMN2 expression. We interpret this as partial rescue. Restoring ELAVL3 does not restore TDP-43 function, so a substantial fraction of TDP-43-dependent mis-splicing likely persists and continues to limit full-length transcript output. The two readouts also differ in scale. The cryptic transcript is nearly absent in control cells and appears upon TDP-43 loss, so a 50% reduction is readily detected. Full-length STMN2 is far more abundant, and a modest increase may fall within the variability of RT-qPCR measurements across replicates. Future studies with optimized ASO chemistry and doses and with protein-level readouts will be needed to determine whether the reduction in cryptic splicing translates into functional restoration of STMN2 or other TDP-43-regulated genes.

Our findings also fit with evidence that loss of individual TDP-43 targets contributes to disease. Cryptic splicing of STMN2 reduces full-length STMN2, which is required for axonal maintenance and regeneration (Klim et al., 2019, Melamed et al., 2019), and inclusion of the UNC13A cryptic exon, which is promoted by ALS/FTD risk variants, reduces UNC13A, a protein essential for synaptic transmission (Ma et al., 2022, Brown et al., 2022). Because restoring ELAVL3 reduced STMN2 cryptic exon inclusion and the CLIP-seq overlap suggests ELAVL3 may influence many TDP-43 targets, ELAVL3 could offer an opportunity to correct several TDP-43-dependent splicing defects at once, rather than one gene at a time. Whether this extends to UNC13A remains to be tested.

Further work is needed to dissect the specific mechanistic interplay between ELAVL3 and TDP-43. It remains unknown how ELAVL3 loss downregulates TDP-43. One potential mechanism is ELAVL3 binding to the TDP-43 3’ UTR to modulate its mRNA half-life, given the well-established role of ELAVL proteins in regulating RNA stability. A feed-forward loop has also been described between TDP-43 and another RBP, SFPQ. TDP-43 loss triggers NMD-linked SFPQ polyadenylation, which in turn downregulates TDP-43 through alternative usage of an NMD transcript, and cytoplasmic SFPQ condensates sequester and mislocalize TDP-43 (Hogan et al., 2026). Together, these findings highlight the complexity of interconnected regulation among RBPs, which may worsen neurodegeneration.

One caveat of our CLIP analysis is that the CLIP-seq data were generated by pulling down neuronal ELAVLs collectively rather than ELAVL3 alone (Scheckel et al., 2016), so the overlapped cryptic exon genes may over-represent ELAVL3 targets. However, we found no compensatory upregulation of the other neuronal ELAVLs after ELAVL3 knockdown in the iPSC model (Supplementary Figure 3A). These results suggest that the loss of ELAVL3 cannot be readily compensated by its paralogs, and that ELAVL3 may be uniquely positioned to maintain neuronal function. In addition, we were able to validate the induction of four TDP-43 cryptic exons in iPSC neurons with ELAVL3 knockdown. The other genes in the cryptic splicing landscape remain to be investigated.

## Methods

### iPSC maintenance and NGN2 neuron differentiation

iPSC lines were CRISPR-edited to contain a doxycycline-inducible NGN2 overexpression cassette in the AAVS1-safe harbor site in the genome. iPSCs were expanded for two passages before lifting with Accutase (Gibco #A1110501) to plate for NGN2-induced neurons (NGN2-iNs, NGN2-iN7s) differentiation. Cells were plated in tissue culture-treated (TC-treated) T175 flasks coated with hESC-Matrigel (Corning #354277) at 60,000 cells/cm2 in Complete mTeSR-Plus media supplemented with 10µM ROCKi (Y-27632 dihydrochloride, ROCK-inhibitor, Tocris #1254). The following day, cells were switched to Neuronal Induction Media (NIM: DMEM/F12 media, 1X MEM Non-essential amino acids, 0.3% D-Glucose, and 1X N2 Supplement B) supplemented with 10ng/ml BDNF, 10ng/ml CNTF, and 1µg/ml DOX to initiate differentiation (Day 0). Complete media changes were performed daily with Complete NIM until Day 3 of differentiation. On Day 3, cells were lifted again using Accutase and replated into TC-treated T175 flasks co-coated with 0.01% poly-l-ornithine (PLO) and 28µg/ml Growth Factor Reduced-Matrigel (GFR-Matrigel) at 110,000 cells/cm2 in Complete NIM supplemented with 10µM ROCKi (Day 3). The following day (Day 4), cells were switched to Neurobasal Media (NBM: Neurobasal Media, 1X GlutaMAX, 0.3% D-Glucose, 1X MEM Non-essential amino acids, 1X B27 supplement) supplemented with 10ng/ml BDNF, 10ng/ml CNTF, 10ng/ml GDNF, 10µM DAPT, 200nM Ascorbic Acid, 200µM Dibutyryl-cAMP, 1µg/ml Laminin, and 1µg/ml DOX. On Day 5, cells were treated for 24 hours with 2.5µM Ara-C in Complete NBM. On Day 6, a half-media change was performed with Complete NBM and Ara-C was removed from the media. Day 7 NGN2-induced neurons (NGN2-iN7s) were cryopreserved by first lifting with Accutase supplemented with 10µM ROCKi for 1 hour at 37°C, passing through a 40 µm strainer, manually counted using Trypan Blue and Hemocytometer, centrifuging at 200g for 4 minutes, and resuspending in Freezing Medium (70% KnockOut Serum Replacement, 20% 1M Trehalose, 10% DMSO) at a density of 7 million viable cells/vial.

For assays, cells were thawed and resuspended in NBM media supplemented with 10ng/ml BDNF, 10ng/ml CNTF, 10ng/ml GDNF, 200nM Ascorbic Acid, 200µM dibutyryl-cAMP, 1µg/ml Laminin, and 10µM ROCKi to seed plates co-coated with 0.01% PLO and (1:50) iMatrix-511 at 110,000 cells/cm2. The following day, a half-media change was performed with Complete NBM Day 7 to slowly remove ROCKi from cultures. On Day 10, a half-media change was performed to slowly transition NGN2-iNs to BrainPhys media (BrainPhys media, 1X NeuroCult SM1 supplement, 1X N2 supplement A, and 0.3% D-Glucose) supplemented with BDNF, CNTF, GDNF, Ascorbic Acid, dbcAMP, and Laminin at the same concentrations as Complete NBM. Half-media changes were performed twice a week until assaying. Batches of NGN2-iN7s were routinely quality controlled for mycoplasma and sterility screening, thawing viability, and >80% canonical marker expression (MAP2+, NeuN+ cells).

### Mouse astrocyte isolation

E18 mouse embryos were harvested and cortical tissue was dissected. The tissue was dissociated using the Miltenyi Neural Tissue Dissociation kit (Miltenyi Biotec, 130-092-628) as per manufacturer’s instructions. Briefly, the tissue after dissection was washed with D-PBS without calcium and magnesium (Thermo Fisher Scientific, 14190144). After washing, the tissue was transferred into a gentleMACS C tube (Miltenyi Biotec, 130-093-237) containing 1960ul of enzyme mix 1 (1910ul buffer Z + 50ul enzyme P). The tissue was then incubated for 15 minutes at 37C under slow rotation. The tissue was then dissociated by putting the C tube into the gentleMACS dissociator (Miltenyi Biotec, 130-134-030) using the gentleMACS program m_brain_01. After dissociation, the C tube was incubated for another 15 min at 37C under rotation. Tissue dissociation was again performed using the gentleMACS program m_brain_02 on the gentleMACS dissociator. 30ul of enzyme mix 2 was added (30ul buffer Y + 15ul enzyme A) to the C tube. After dissociation the sample was incubated for another 10 minutes at 37C under slow rotation. After incubation, the tissue was dissociated using the gentleMACS program m_brain_3 on the gentleMACS dissociator. The dissociated tissue was strained through a 70 micron MACS smart strainer (Miltenyi Biotec, 130-098-463) placed on a 50ml tube. The strainer was washed with astrocyte growth media. The cells were pelleted at 300Xg for 10 minutes at room temperature and the pellet was resuspended in Astrocyte growth medium (Lonza, AGM-Astrocyte Growth Medium BulletKit®-CC-3186). Following resuspension, the cell viability was determined using the Vi-Cell Blu system (Beckman, Vi-Cell BLU). 10 million cells were plated into a T-150 flask ( Corning, 430825) in AGM medium and cultured for 9-10 days. Complete medium change was performed every three days. After a week, mouse cortical astrocytes were dissociated by incubating the flask with 0.25% trypsin for 5 mins at 37C. Following digestion, the cells were collected in AGM and cell count was performed using the Vi-Cell Blu system. The cells were then pelleted at 300Xg for 10 mins and media was removed and the pellet was resuspended in mFreSR freezing medium (Stem Cell Tech, 05855) to achieve a concentration of 5 million cells per ml. The cell suspension was transferred to cryovials (Corning, 8672) for preservation.

For experiments, the frozen mouse astrocytes were thawed for 3 mins in a 37C water bath. The thawed cells were transferred into a tube containing AGM. The cells were pelleted by centrifugation at 300Xg for 5 mins. Supernatant was removed and the cells were resuspended in AGM and plated into a T-75 cell culture flask (Corning, 3290). The cells were cultured for 5-7 days before using them in co-cultures. For co-culture, the astrocytes were dissociated as described earlier. The cells were collected in AGM and viability was assessed using Vi-Cell Blu system. The appropriate number of cells was added to the NGN2 cell suspension to achieve a 6:1 ratio for co-culture plating in the NGN2 culture media.

### TDP-43 and ELAVL3 knockdown in NGN2 neurons

Day 7 differentiated NGN2 neurons (without and with mouse astrocyte co-culture as indicated in specific experiments) were thawed and plated in PhenoPlate 96-well microplate (Revivity 6055302), at a density of 36,000 neurons or 30,000 neuron : 5000 mouse astrocytes (6:1 ratio) per well. For TDP-43 knockdown, doxycycline-inducible or constitutively expressed TDP-43 shRNA lentivirus was transduced at an MOI of 10 (unless otherwise indicated) on Day 11, alongside with a Non-targeting shRNA Control. For inducible shRNA, DMSO control or 5ug/ml doxycycline (Sigma-Aldrich D3072-1ml) containing media are replaced every 3-4 days. For ELAVL3 knockdown, cells were transduced with ELAVL3 shRNA lentivirus on Day 24 with MOI ranging 1 to 10. shRNA lentiviruses used in this study are listed in **Supplementary Table 1**.

### NMD inhibition

SMG1 inhibitor 11j (MedChem Express HY-124719) was reconstituted in DMSO to make 2.5mM stock solution, aliquoted and stored at -80°C until ready to use. For NMD inhibition in NGN2 neurons, 11j stock was diluted in Complete Neurobasal Media and cells were treated with 0.5uM 11j for 24 hours before RT-PCR analysis.

### ASO reconstitution

ELAVL3 and control ASOs were purchased from IDT with uniform PS 2’MOE, 5’ methylcytosine modification at the 200 nmol scale and sequences and references are listed in **Supplementary Table 2**. Upon receipt, ASOs were reconstituted in nuclease free H2O at approximately 400uM concentration and then sterile-filtered using Costar Spin-X filter tubes (Corning 8160). Reconstituted ASOs were 1:10 diluted with nuclease free H2O and A260 absorbance was measured using a Nanodrop. Corrected ASO concentration was determined using Beer-Lambert equation ((A260*dilution factor*1000000)/(Extinction Coefficient * Path length) = [uM]) and then aliquoted and stored at -20°C until ready to use.

### Tool ASO validation

SH-SY5Y cells are maintained in DMEM:F12 (Gibco 11330-032) supplemented with 10% HI FBS, 1% Glutamax, 1% NEAA, and passaged 1-2 times per week. Non-targeting control siRNA pool (Dharmacon D-001810-10-05) or TDP-43 siRNA pool (Dharmacon L-012394-00-0005) were reverse transfected in to SH-SY5Y cells at 20nM concentration using RNAiMAX according to manufacturer’s protocol and then plated in 96-well microplate for RNA analysis or 24-well plate for protein analysis. Transfected cells are maintained in reduced serum media with 2% HI FBS during and post transfection. 48hrs after siRNA transfection, ASOs were forward transfected into knockdown cells using RNAiMAX at 25nM to 100nM concentration. Cells were lysed for RT-qPCR or Immunoblotting analysis.

### RNA extraction and RT-PCR/qPCR

Total RNA was extracted either manually using RNeasy micro kit (Qiagen 74004) or automated for 96-well microplate using MagMAX 96 Total RNA Isolation Kit (Invitrogen AM1830) with KingFisher instrument according to manufacturer’s protocols and then quantified using Nanodrop8000. ~50-500ng total RNA was used for cDNA synthesis using SuperScript VILO MasterMix (Thermo Fisher 11755500) according to manufacturer’s protocol.

For semi-quantitative RT-PCR, 2ul of cDNA was used for PCR reaction using Platinum II Hot-Start PCR Master Mix (Thermo Fisher 14000012) at 30 cycles and 1ul of PCR product was mixed with D1000 sample buffer (Agilent 5067-5602) and visualized using TapeStation D1000 ScreenTape (Agilent 5067-5582). PCR bands were quantified using TapeStation Analysis software. Percent Spliced-In is calculated by the intensity of cryptic exon band divided by the total of cryptic and full-length band times 100%. PCR primers used in this study (Zeng et al.,2025): ELAVL3-E3-Fwd: TCTGACCCCAATGATGCAGA; ELAVL3-E4-Rev: CCGTACTGGGAGAAGAGCTG.

For qPCR analysis, cDNA was 1:5 to 1:20 diluted and then mixed with TaqMan Gene expression Master Mix (Thermo Fisher 4369016) and relevant primer probe sets (PPS). qPCR was run on a QuantStudio 7 and subsequently analysed using 2^(-ddCt) method. HPRT1 was used as the internal reference control gene. Pre-validated Taqman probe (Thermo Fisher) and customized PPS with 5’ 6-FAM/ZEN/3’ IBFQ chemistry ordered from IDT were used in this study. Taqman Assay listed as follows - TARDBP: Hs00606522_m1 (FAM-MGB); ELAVL1: Hs00171309_m1 (FAM-MGB); ELAVL2: Hs00270011_m1 (FAM-MGB); ELAVL4: Hs00956610_Mh (FAM-MGB); HPRT1: Hs02800695_m1(FAM-MGB). Customized primer and probe sequences are listed in **Supplementary Table 3**.

### Immunoblotting

Cells were lyssed with RIPA lysis buffer (Thermo 89900) supplemented with protease and phosphatase inhibitors (Thermo A32961) and Benzonase (Sigma E1014-25KU), and incubated on ice for 20min followed by centrifugation at 12000rpm at 4C for 20min. Supernatant was collected and mixed with LDS sample buffer (Thermo NP0007) and reducing agent (Thermo NP0009) and boiled at 95C for 5min. Cell lysates were run on a 4–12% acrylamide gradient Bis-Tris gel (Thermo NP0335BOX) in MOPS running buffer (Thermo NP0001), followed by gel transfer to nitrocellulose membrane (Thermo IB301001). Membrane was blocked in TBS blocking buffer (Licor 927-60001) for 1-2 hours at room temperature followed by primary antibody incubation at 4C overnight. Then the membrane was washed three times in TBST, 5 min each, followed by secondary antibody incubation for 1 hour at room temperature. Membrane was then washed three times again in TBST, 5min each, and imaged and quantified using Odyssey CLX system. Primary and secondary antibodies were diluted in TBS antibody diluent (Licor 927-65001). Primary antibodies used: ELAVL3 Proteintech 55047-1-AP 1:500; TDP-43 Proteintech 10782-2-AP 1:1500; Beta Tubulin Proteintech 66240-1-Ig 1:6000. Secondary antibodies used: IRDye® 800CW Donkey anti-Rabbit IgG Secondary Antibody Licor 92532213; IRDye® 680RD Goat anti-Mouse IgG Secondary Antibody Licor 92668070.

### Neurite outgrowth assay

Neurolight Synapsin-Orange lentivirus reporter (Sartorius 4758) or customized Synapsin promoter TagRFP lentivirus reporter was transduced into Day 11 neuronal co-culture at the dose of 1ul per well or MOI = 3 respectively for 96-well microplate. Live cell imaging using IncuCyte SX5 equipped with an environmental control incubator was performed on these cells at 20x magnification using phase-contrast and orange fluorescence channels every 24hrs during the timeline per experiment. 6 or more replicates were set up per condition and 9 images per well were collected. Data were analysed using IncuCyte NeuroTrack Module to quantify neurite length and number of branch points.

### Immunocytochemistry

Neuronal co-culture was fixed with 4% paraformaldehyde (Thermo 50-980-495) in DPBS with Ca2+/Mg2+ (Gibco 14040133) and incubated at room temperature for 15min. A second fixation step was performed with an additional 15min incubation, followed by three rinses using cold DPBS. Cells were permeabilized and blocked in blocking buffer with 0.1% Triton X-100 (Thermo HFH10) and 5% Donkey Serum (Jackson Immuno Research 017-000-121) diluted in DPBS for 1hr incubation at room temperature. Cells were then incubated with primary antibodies at 4C overnight (MAP2 ProteinTech 67015-1-Ig 1:1000; TDP-43 Proteintech 10782-2-AP 1:3000), followed by two rinses with DPBS. Secondary antibodies and nucleus staining by Hoechst 33342 were added to the plate and incubated at room temperature for 1hr protected from light (Donkey anti-Mouse IgG (H+L) Highly Cross-Adsorbed Secondary Antibody, Alexa Fluor™ Plus 555 Thermo A32773 1:1000; Donkey anti-Rabbit IgG (H+L) Highly Cross-Adsorbed Secondary Antibody, Alexa Fluor™ Plus 647 Thermo A32795TR 1:1000; Hoechst 33342 Solution Thermo 62249 1:20,000). Cells were rinsed with DPBS twice prior to imaging. During all procedures, ~50ul of solution was left in each well to prevent the cells from drying out. Image acquisition was performed using Opera Phenix high content imaging system at 40x magnification, 10 fields per well with Z-stacking. Analysis was performed using Revvity Signals Image Artist system with customized scripts.

### Cryptic splicing CLIP-seq overlap analysis

Cryptic exons listed were acquired from the references (Ma et al., 2022, Newton et al., 2026). Neuronal ELAVL CLIP-seq RNA targets and TDP-43 CLIP-seq RNA targets were accessed from the ENCORI database (Zhou et al., 2026) built on TDP-43 and neuronal ELAVL CLIP-seq datasets (Brown et al., 2022, Scheckel et al., 2016, Wu et al., 2016, Hallegger et al., 2021, Tollervey et al., 2011). Comparisons across four lists were performed and results were visualized in UpSet plot.

### Statistical analysis

Statistical tests including t-tests and one-way and two-way ANOVA were performed using GraphPad Prism and statistical significance was noted as specific p-value or asterisks (*, p

<0.05; **, p < 0.01; ***, p < 0.001; ****, p < 0.0001; ns, not significant).

## Acknowledgements

The authors would like to acknowledge additional investigation, methodology, reagent support and scientific discussion from Chongyang Han, Anna Vysochan, Jay Spampanato, Cathy Jia, Wenjie Ren, Laura Agosto, Kesav Meganathan, Charlie Harlow, Audrey Chu, Guhan Nagappan.

## Authorship contributions

**XC**: Conceptualization, Investigation, Methodology, Formal analysis, Visualization, Writing – original draft. **CM**: Investigation, Formal analysis. **LG**: Methodology, Writing – methods. **BS**: Methodology. **BA**: Supervision, Writing – review and editing. **TW**: Methodology. **AK**: Methodology, Writing – methods. **HZ**: Investigation. **AM**: Investigation. **PD**: Supervision. **QL**: Supervision, Writing – review and editing. **SK**: Conceptualization, Supervision, Writing – review and editing. **JI**: Conceptualization, Supervision, Writing – review and editing.

