## Supplemental Information for "TDP-43 and ELAVL3 Loss-of-function forms a Feed-forward Cascade Amplifying Neurodegeneration"

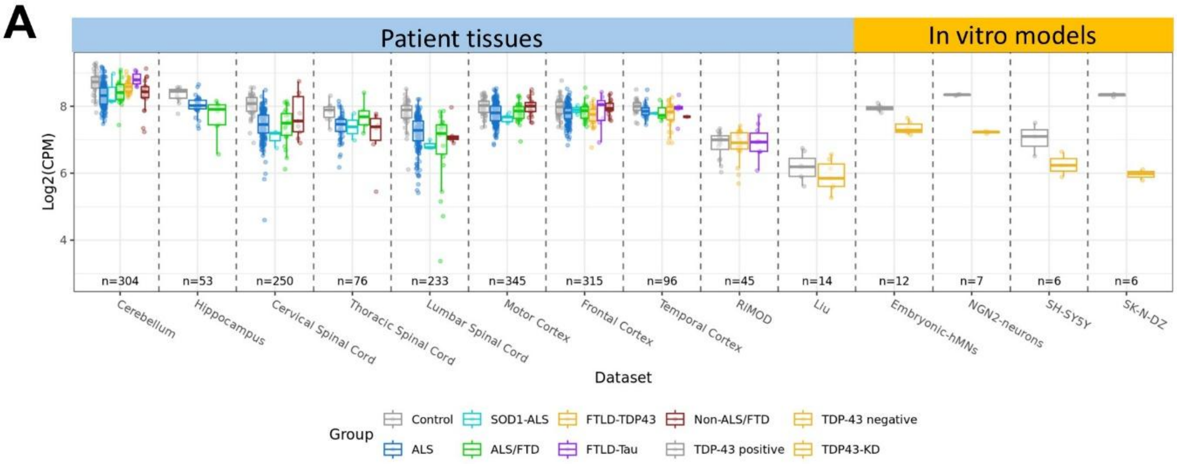



**Supplementary Figure 1. A trend of ELAVL3 downregulation in ALS/FTD patient tissues and cellular models with TDP-43 knockdown.**

**(A)** ELAVL3 gene expression in meta-analysis of bulk RNA-seq profiles of ALS, FTD, and healthy controls and in vitro models with TDP-43 knockdown (Newton et al., 2026)

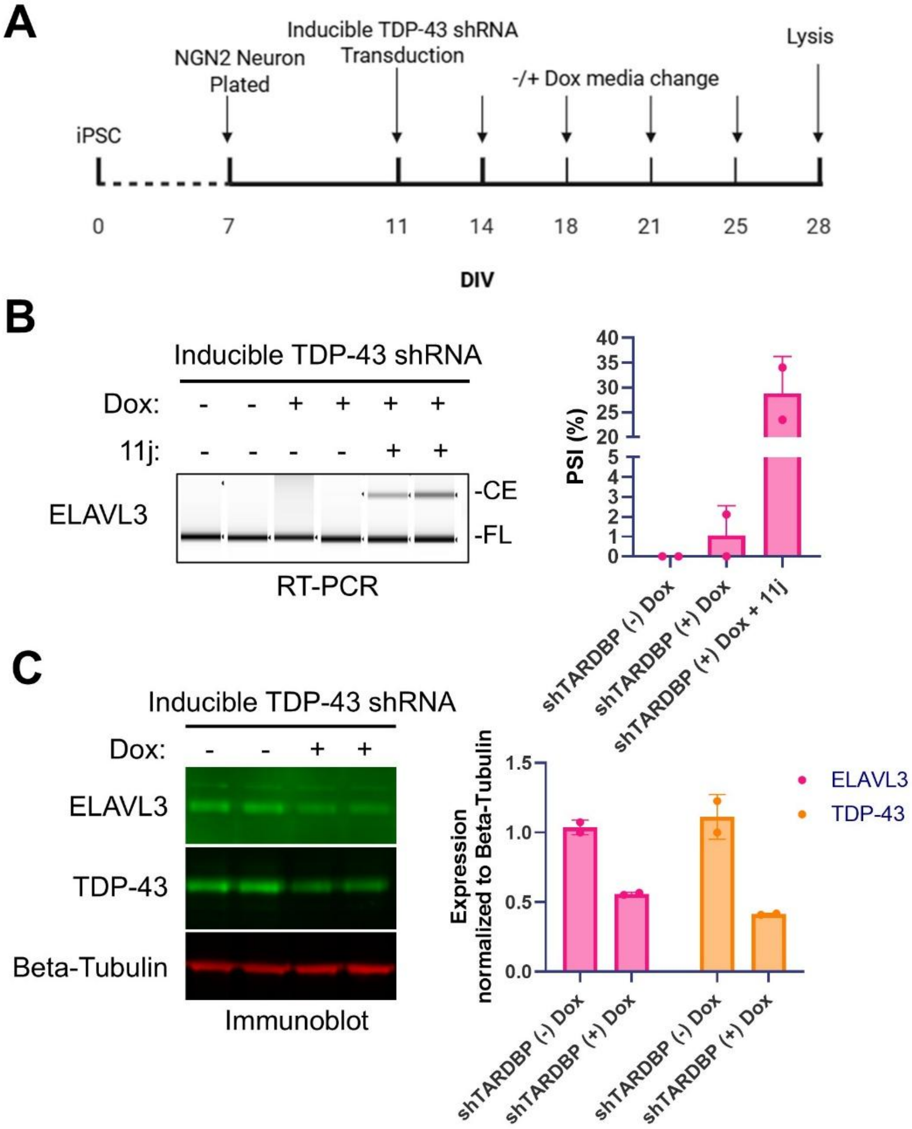


**Supplementary Figure 2. TDP-43 loss-of-function triggers ELAVL3 cryptic splicing and protein loss through nonsense-mediated decay.**

**(A)** Schematic of NGN2 neurons transduced with doxycycline-inducible shRNA targeting TDP-43. **(B)** Semi-quantitative RT-PCR analysis of ELAVL3 cryptic splicing in inducible TDP-43 knockdown NGN2 neurons with and without NMD inhibition by 11j. **(C)** Western blot analysis of ELAVL3 and TDP-43 expression in inducible TDP-43 knockdown neurons. Protein expression was normalized to Beta-Tubulin as the loading control. Data are mean ± SD (n = 2).

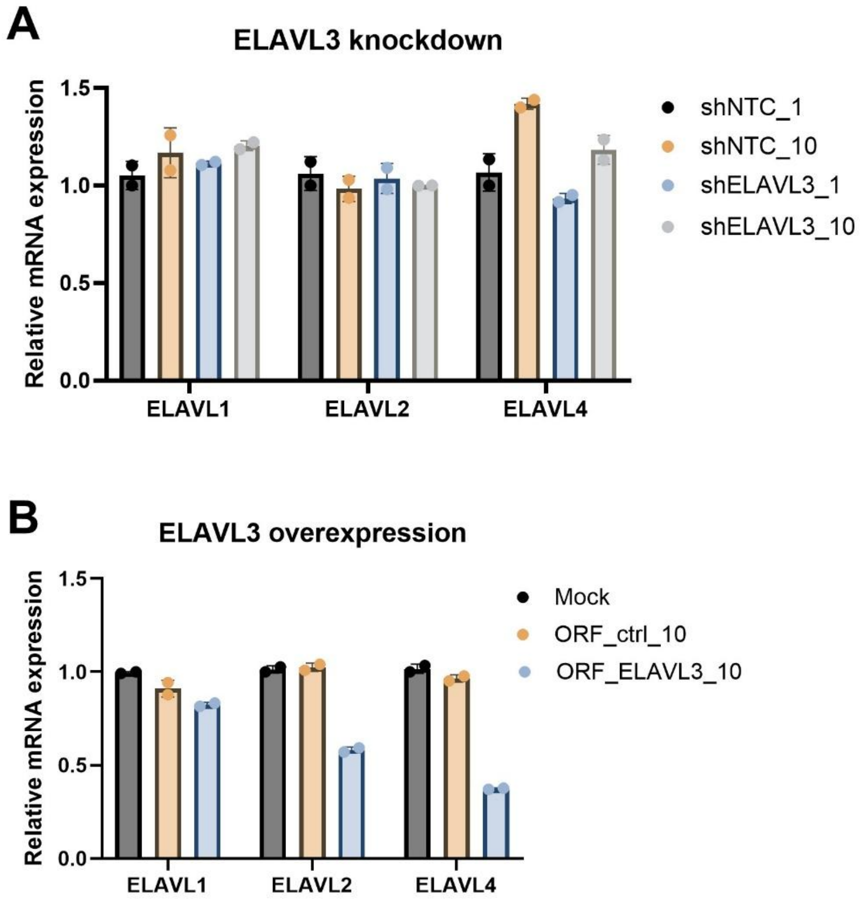



**Supplementary Figure 3. Loss of ELAVL3 does not cross-activate its paralogs.**

**(A)** RT-qPCR analysis of ELAVL1, ELAVL2 and ELAVL4 expression in NGN2 neurons with ELAVL3 knockdown versus non-targeting control at MOI = 1 and 10. **(B)** RT-qPCR analysis of ELAVL1, ELAVL2, and ELAVL4 expression in NGN2 neurons transduced with lentivirus overexpressing ELAVL3 ORF relative to control ORF. Data are mean ± SD (n = 2).

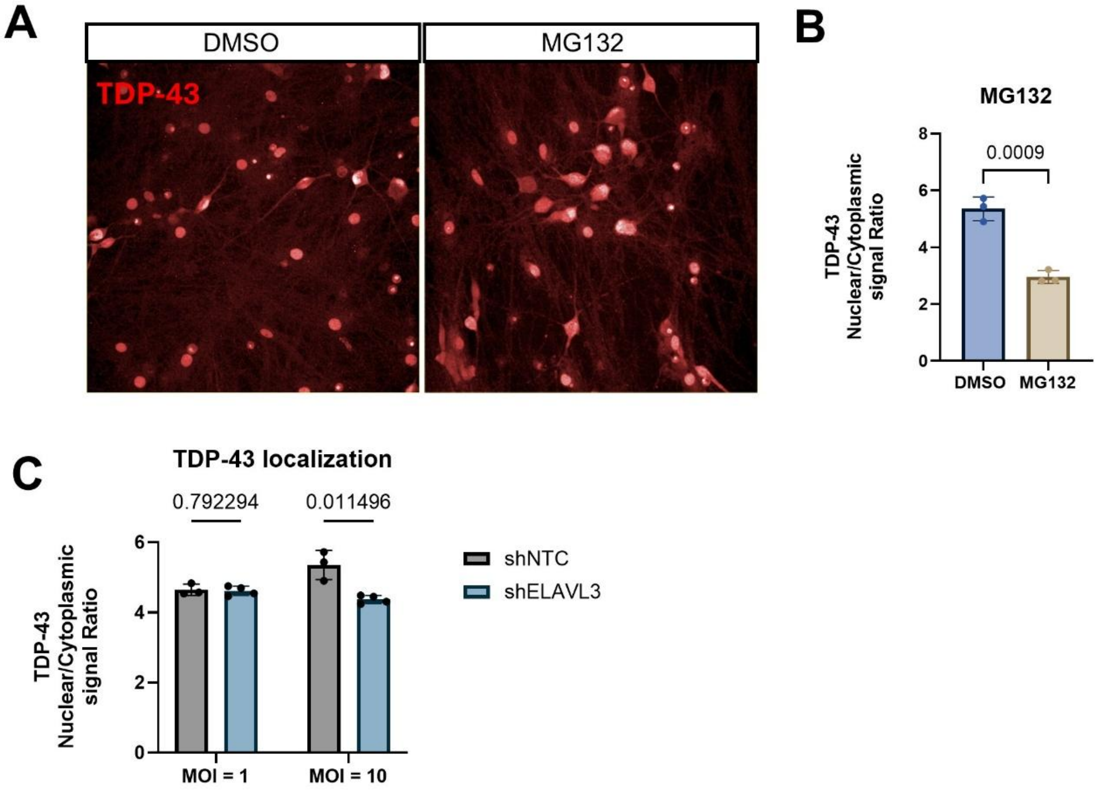


**Supplementary Figure 4. Loss of ELAVL3 does not change the localization of TDP-43.**

**(A)** Representative TDP-43 staining images of NGN2 neurons and mouse astrocytes co-cultured with MG132 treatment (1 µM for 24 hours) or DMSO control. **(B)** Quantification of TDP-43 nuclear to cytoplasmic signal ratio in MG132 treated cells versus DMSO control. **(C)** Quantification of TDP-43 nuclear to cytoplasmic signal ratio in ELAVL3 knockdown versus non-targeting control (NTC) at MOI = 1 and 10. Data are mean ± SD (n = 3-4). Statistical significance was analyzed by unpaired t-test with p value displayed.

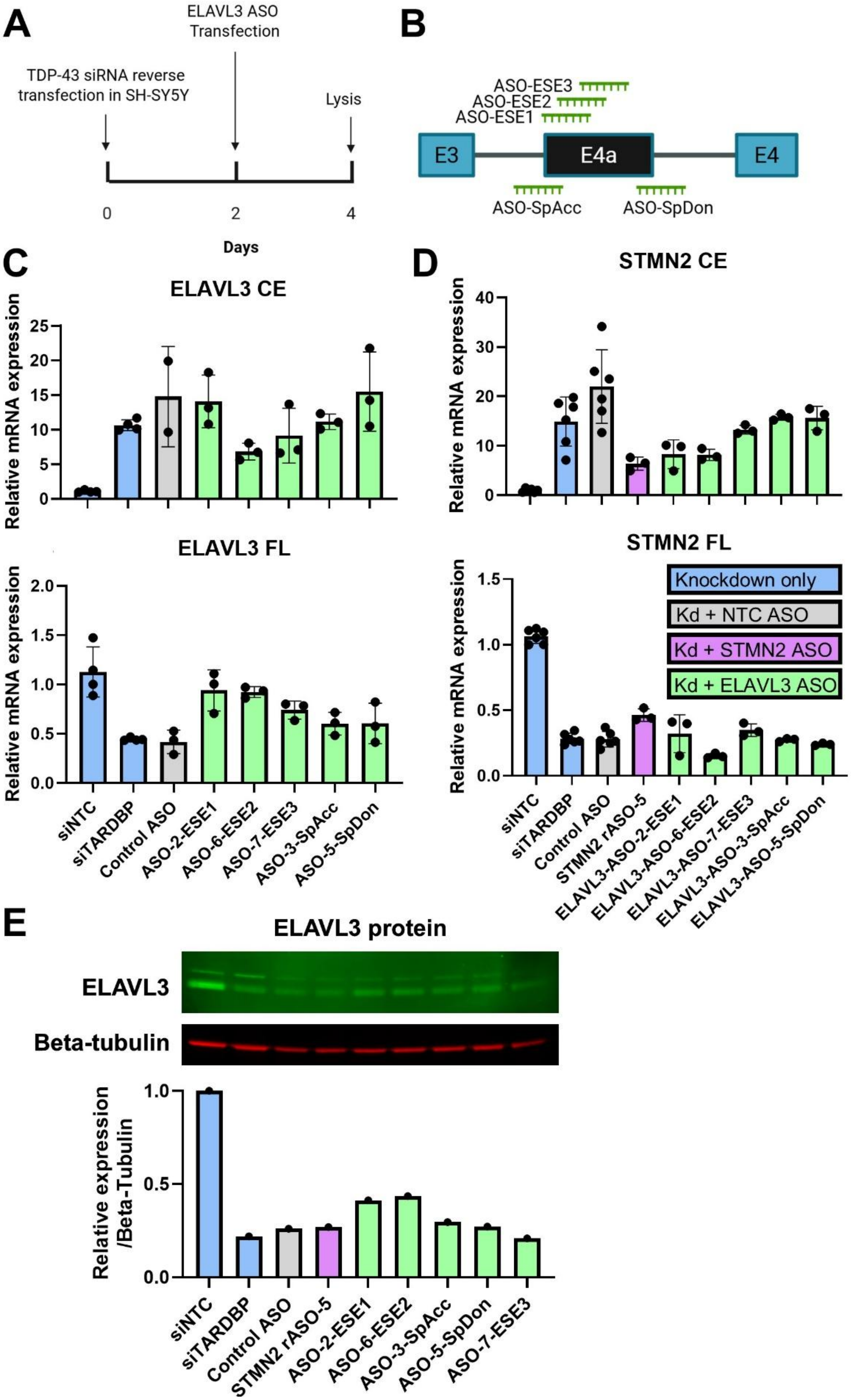

A
TDP-43 siRNA reverse transfection in SH-SY5Y
ELAVL3 ASO Transfection
Lysis
0
2
4
Days
B
ASO-ESE3
ASO-ESE2
ASO-ESE1
E3
E4a
E4
ASO-SpAcc
ASO-SpDon
C
ELAVL3 CE
Relative mRNA expression
25
20
15
10
5
0
ELAVL3 FL
Relative mRNA expression
2.0
1.5
1.0
0.5
0.0
siNTC
siTARDBP
Control ASO
ASO-2-ESE1
ASO-6-ESE2
ASO-7-ESE3
ASO-3-SpAcc
ASO-5-SpDon
D
STMN2 CE
Relative mRNA expression
40
30
20
10
0
STMN2 FL
Relative mRNA expression
1.5
1.0
0.5
0.0
Knockdown only
Kd + NTC ASO
Kd + STMN2 ASO
Kd + ELAVL3 ASO
siNTC
siTARDBP
Control ASO
STMN2 rASO-5
ELAVL3-ASO-2-ESE1
ELAVL3-ASO-6-ESE2
ELAVL3-ASO-7-ESE3
ELAVL3-ASO-3-SpAcc
ELAVL3-ASO-5-SpDon
E
ELAVL3 protein
ELAVL3
Beta-tubulin
Relative expression /Beta-Tubulin
1.0
0.5
0.0
siNTC
siTARDBP
Control ASO
STMN2 rASO-5
ASO-2-ESE1
ASO-6-ESE2
ASO-3-SpAcc
ASO-5-SpDon
ASO-7-ESE3

**Supplementary Figure 5**. **ELAVL3 splice-switch ASO rescues the TDP-43-dependent ELAVL3 and STMN2 cryptic splicing in SH-SY5Y.**

**(A)** Schematic of siRNA mediated TDP-43 knockdown followed by ELAVL3 ASO rescue in SH-SY5Y cells. **(B)** Schematic of five tool ELAVL3 ASOs targeting the splicing acceptor site, the splicing donor site, and a putative exonic splicing enhancer. **(C)** RT-qPCR analysis of ELAVL3 cryptic exon and full-length transcripts in response to Non-targeting control siRNA, TDP-43 siRNA, TDP-43 knockdown rescued by non-targeting control ASO, STMN2 ASO (STMN2 rASO-5) (Ref), and five ELAVL3 ASOs (ASO-2-ESE1, ASO-6-ESE2, ASO-7-ESE3, ASO-3-SpAcc, ASO-5-SpDon). **(D)** RT-qPCR analysis of STMN2 cryptic exon and full-length transcripts in the conditions described above. CE, cryptic exon transcripts; FL, full-length transcripts. Data are mean ± SD (n = 3-6). **(E)** Western blot analysis of ELAVL3 expression in TDP-43 knockdown and ASO rescue conditions as stated above. Protein expression was normalized to Beta-Tubulin as the loading control.

**Supplementary Table 1. shRNA lentivirus used in this study**

| Target gene | Vendor | Catalog # | Sequence 5’-3’ |
| --- | --- | --- | --- |
| Non-Mammalian Control | Millipore | SHC002HN | CAACAAGATGAAGAGCACCAA |
| TARDBP | Millipore | TRCN0000276307 | AGATCTTAAGACTGGTCATTC |
| ELAVL3 | Millipore | TRCN0000063731 | GCTACGGGTTTGTGAACTATT |
| SMARTvector Non-targeting control | Horizon | VSC6580 | Not available |
| SMARTvector Inducible Human TARDBP | Horizon | V3SH7670-226556852 | Not available |

**Supplementary Table 2. ASO used in this study**

| ASO name | Sequence 5’-3’ | Reference |
| --- | --- | --- |
| ELAVL3-ASO-2-ESE1 | AGTCACAGTGTCACATGCAC | WO2025076126A1 |
| ELAVL3-ASO-6-ESE2 | ACAGCCGGAGTCACAGTGTCA | WO2025076126A1 |
| ELAVL3-ASO-7-ESE3 | CCATCAGGTCACAGCCGGAGTCA | WO2025076126A1 |
| ELAVL3-ASO-3-SpAcc | GTCACATGCACCTGTCAAAT | WO2025076126A1 |
| ELAVL3-ASO-5-SpDon | ACCACATACCCATCACAGCG | WO2025076126A1 |
| STMN2 rASO-5 | CGCATTCACATTCATTTC | Baughn et al., Science 2023 |
| Control ASO | CCTATAGGACTATCCAGGAA | Baughn et al., Science 2023 |

**Supplementary Table 3. RT-qPCR Primers used in this study**

| Transcript | Forward primer | Reverse primer | Probe | Reference |
| --- | --- | --- | --- | --- |
| ELAVL3 CE | CGCTGTGATGGTGTCCTATG | CCGTACTGGGAGAAGAGCTG | CCATCTCTTTCTGGCTCATGGTCTTGG | Customized |
| ELAVL3 FL | GACCATCAAGGTGTCCTATGC | CCGTACTGGGAGAAGAGCTG | CCATCTCTTTCTGGCTCATGGTCTTGG | Customized |
| STMN2 CE | ACAGCAATGGGACTCGGCAG | GCAGGCTGTCTGTCTCTCTC | CACACACGCACACATGCTCACACAG | Customized |
| STMN2 FL | ACAGCAATGGCCTACAAGGA | gtatagatgttgaTGTTGCGAGGT | AAGGAGCTGTCCATGCTGTCACTGATC | Customized |
| HDGFL2 CE | GAAGAAAGCAGCGGTCCG | GCCCCTTTCCAAACCAGATG | CGCCACGGAGGGGCCCTCT | Newton et al. 2026 |
| ATG4B CE | AGTGTGCATGGATGAGTGTG | GGCACCAATCATTGAAGTCATC | AGCCATGGGGTTTTTCTGTAAGACTG | Newton et al. 2026 |
| PFKP CE | GACGAGAGCTTCCACTGCC | GGCACCAATCATTGAAGTCATC | CCATCGCTGTGGGGTTTTTCTGTAAG | Newton et al. 2026 |
